# Line-dependent variation of plant-derived nanovesicles isolated from *Momordica charantia* on acetylcholinesterase-inhibitory activity in vitro

**DOI:** 10.64898/2026.12.14.774083

**Authors:** Ekkaphot Khongkla, Panitch Boonsnongcheep, Pipob Suwanchaikasem, Anthimos Kampouridis

**Affiliations:** Research Center for Neuroscience, Institute of Molecular Biosciences, Mahidol University, Nakhon Pathom, Thailand; Institute of Molecular Biosciences, Mahidol University, Nakhon Pathom, Thailand; Baiya Phytopharm Co., Ltd., Bangkok, Thailand; Scientist Cucurbit Breeding, East and Southeast Asia (ESEA) World Vegetable Center, Research and Training Station Kasetsart University, Kamphaeng Saen Campus Kamphaeng Saen, Nakhon Pathom, Thailand

**Keywords:** *Momordica charantia*, Plant-derived nanovesicles, Acetylcholinesterase, SH-SY5Y, Functional food

## Abstract

Plant-derived nanovesicles (PDNVs) are gaining increasing attention as naturally occurring nanoparticles with potential applications in biomedical research. Although their bioactive properties have been investigated across various plant species, the extent to which these properties vary among cultivars of the same species remains largely unexplored. This study investigated cultivar-dependent differences in the physicochemical characteristics and biological activities of nanovesicles isolated from four *Momordica charantia* lines, with particular emphasis on their effects on neuronal cell viability and acetylcholinesterase (AChE) activity. Nanovesicles were isolated by differential centrifugation and ultrafiltration and subsequently characterized for their physicochemical properties and biological effects in human SH-SY5Y neuron-like cells. Metabolite profiling of a selected nanovesicle preparation was also conducted using liquid chromatography–mass spectrometry. Nanoparticle tracking analysis revealed nanoscale particle populations with modal sizes ranging from 82.5 to 117.5 nm, while cryogenic electron microscopy demonstrated characteristic vesicular structures with double-membrane appearances. All four preparations contained detectable phenolic and flavonoid compounds, although their antioxidant activities were limited. Fluorescence imaging provided evidence supporting the cellular uptake of nanovesicles by SH-SY5Y cells. Notably, their effects on cell viability varied substantially among cultivars, demonstrating distinct biological profiles despite their shared botanical origin. Of particular interest, nanovesicles from the spiny line (MCNV11) reduced cellular AChE activity to approximately 70% of the untreated control. Metabolomic profiling of MCNV11 further revealed 529 putative metabolites distributed across 192 ontology classes, with triterpene saponins and triterpenoids representing the predominant metabolite classes. Collectively, these findings demonstrate cultivar-dependent variation in the biological properties of *M. charantia*-derived nanovesicles and identify their potential to modulate cellular AChE activity. This study highlights the importance of plant selection and botanical characterization in the development and reproducibility of PDNV-based biomedical research.

**Highlights:**

- *Momordica charantia*-derived nanovesicles (MCNVs) exhibited cultivar-dependent biological properties.
- Cultivar-dependent differences were observed in cell viability and cellular acetylcholinesterase (AChE) activity.
- MCNV11 reduced cellular AChE activity to approximately 70% in human SH-SY5Y cells.
- LC–MS based metabolomic profiling of MCNV11 identified 529 putative metabolites across 192 ontology classes.
- Triterpene saponins and triterpenoids were the predominant metabolite classes identified in MCNV11.

## 1. Introduction

Alzheimer’s disease (AD) is a progressive neurodegenerative disorder and the most common cause of dementia[1]. It is characterized by progressive cognitive decline, memory impairment, and deterioration in the ability to perform daily activities, which collectively impose a considerable burden on patients, caregivers, and healthcare systems[2,3]. Despite extensive research into the underlying mechanisms of AD, effective therapeutic strategies capable of substantially modifying disease progression remain limited.

One of the major neurochemical alterations associated with AD is the disruption of cholinergic neurotransmission. Acetylcholinesterase (AChE), an enzyme predominantly localized at cholinergic synapses, regulates the duration and intensity of cholinergic signaling by hydrolyzing acetylcholine into choline and acetate within the synaptic cleft. Reduced cholinergic neurotransmission has been associated with cognitive impairment in patients with AD[4]. Consequently, inhibition of AChE represents an established therapeutic strategy for improving cholinergic neurotransmission and alleviating cognitive symptoms. Currently approved AChE inhibitors, including donepezil, rivastigmine, and galantamine, are widely used for the symptomatic management of AD[4–7]. However, their clinical use is limited by adverse effects. Therefore, identifying alternative AChE inhibitors, particularly those derived from natural edible sources, represents a promising research direction for developing complementary therapeutic strategies for AD.

Recently, edible plant-derived nanovesicles (PDNVs) have emerged as promising natural nanocarriers containing diverse bioactive constituents, with potential advantages including biocompatibility, low toxicity, interkingdom communication, and scalability[8–10]. Their potential to cross biological barriers, including the blood–brain barrier (BBB), further supports their investigation as natural carriers for brain-targeted delivery[11,12]. Despite their structural and functional similarities to mammalian extracellular vehicles (EVs) and growing biomedical interest, no evidence has yet established the AChE-inhibitory activity of PDNVs, representing an unexplored area for potential neurotherapeutic applications. The molecular composition and biological properties of PDNVs may vary depending on plant species, tissue sources, physiological conditions, and genetic background within the same species. However, most studies have focused on a single strain within a given plant species, and no study has compared the biological activities of PDNVs derived from different strains of the same plant species. Such variations may influence nanovesicle characteristics and bioactivities, highlighting the need for comparative investigations across different plant strains.

*Momordica charantia* Linn., commonly known as bitter melon or bitter gourd, belongs to the gourd or cucumber family Cucurbitaceae and is widely cultivated in Asia and is recognized as a functional food rich in diverse phytochemical constituents. This plant exhibits a broad range of biological activities, including antidiabetic and neuroprotective effects[13–16]. AChE-inhibitory activity has recently been reported in *M. charantia* extracts[17–19], although whether this activity is also exhibited by *M. charantia*-derived PDNVs remains unknown. Notably, *M. charantia* cultivars display considerable phenotypic variation, particularly in fruit morphology and pericarp coloration, ranging from white and white-green to pale green and dark green. Indeed, targeted metabolomic profiling of *M. charantia* pericarps with different fruit colors revealed distinct color-dependent metabolite profiles [20,21]. Although previous studies have primarily focused on conventional *M. charantia* extracts, PDNVs isolated from *M. charantia* fruits represent a promising source of naturally derived bioactive nanoparticles with a broad range of biomedical applications [22–28]. However, whether their biological activities vary among different lines and cultivars remains largely unexplored. The considerable phytochemical diversity among these different materials makes this species a particularly interesting model for exploring strain-dependent variations in nanovesicles’ biological activities.

This study aimed to characterize *M. charantia* -derived nanovesicles (MCNVs) isolated from four different *M. charantia* lines and compare their effects on cell viability and AChE activity in neuron-like SH-SY5Y cells. Our findings provide the first comparative evidence that nanovesicles isolated from different lines of the same plant species may exhibit distinct biological activities, highlighting the potential influence of strain-dependent variation on nanovesicle bioactivity. These findings underscore the importance of characterizing and reporting the specific plant phenotypic variety used as a source of nanovesicles to ensure reproducibility and facilitate meaningful comparisons across studies of nanovesicle-based bioactive materials.

## 2. Materials and methods

### 2.1 Isolation of exosome-like nanovesicles from Momordica *charantia*

Fresh bitter gourd fruits were obtained from the Cucurbit breeding program of the World Vegetable Center located at Research and Training Station Kasetsart University, Kamphaeng Saen Campus, Kamphaeng Saen District, Nakhon Pathom, Thailand, and selected by Dr. Anthimos Kampouridis based on different popular commercial fruit profiles. The plants were thoroughly washed three times with distilled water to remove surface contaminants. The protocol was performed as described in our previous studies [29,30] and illustrated in **Fig 1**. The fruits were weighed, and 0.5 kg of each plant material was homogenized in 2 L of phosphate-buffered saline (PBS) using a homogenizer for 5 min. The resulting homogenates were passed through white filter cloth to remove large fibrous materials. This filtration step was repeated twice, and the filtrates were collected for subsequent differential centrifugation at 4°C. Briefly, the filtrates were centrifuged at 10,000 × g for 15 min (twice), followed by centrifugation at 50,000 × g for 30 min. After each centrifugation step, the supernatants were carefully collected, while the pellets were discarded. Before ultracentrifugation, the collected supernatants were passed through a 0.45-µm membrane filter and subsequently centrifuged at 100,000 × g for 60 min at 4°C. The resulting pellets were resuspended in 1 mL of Dulbecco’s phosphate-buffered saline (DPBS) supplemented with MgCl₂ and CaCl₂ (Sigma-Aldrich, D8662). The resuspended samples were then passed through a 0.45-µm membrane filter, followed by ultrafiltration using Macrosep Advance centrifugal devices equipped with an Omega 100K membrane (Cytiva, MAP100C37), according to the manufacturer’s instructions. Finally, the nanovesicle-containing preparations were passed through a 0.22-µm membrane filter and stored at −80°C for long-term storage or at −20°C for subsequent analyses.

**Figure 1.**
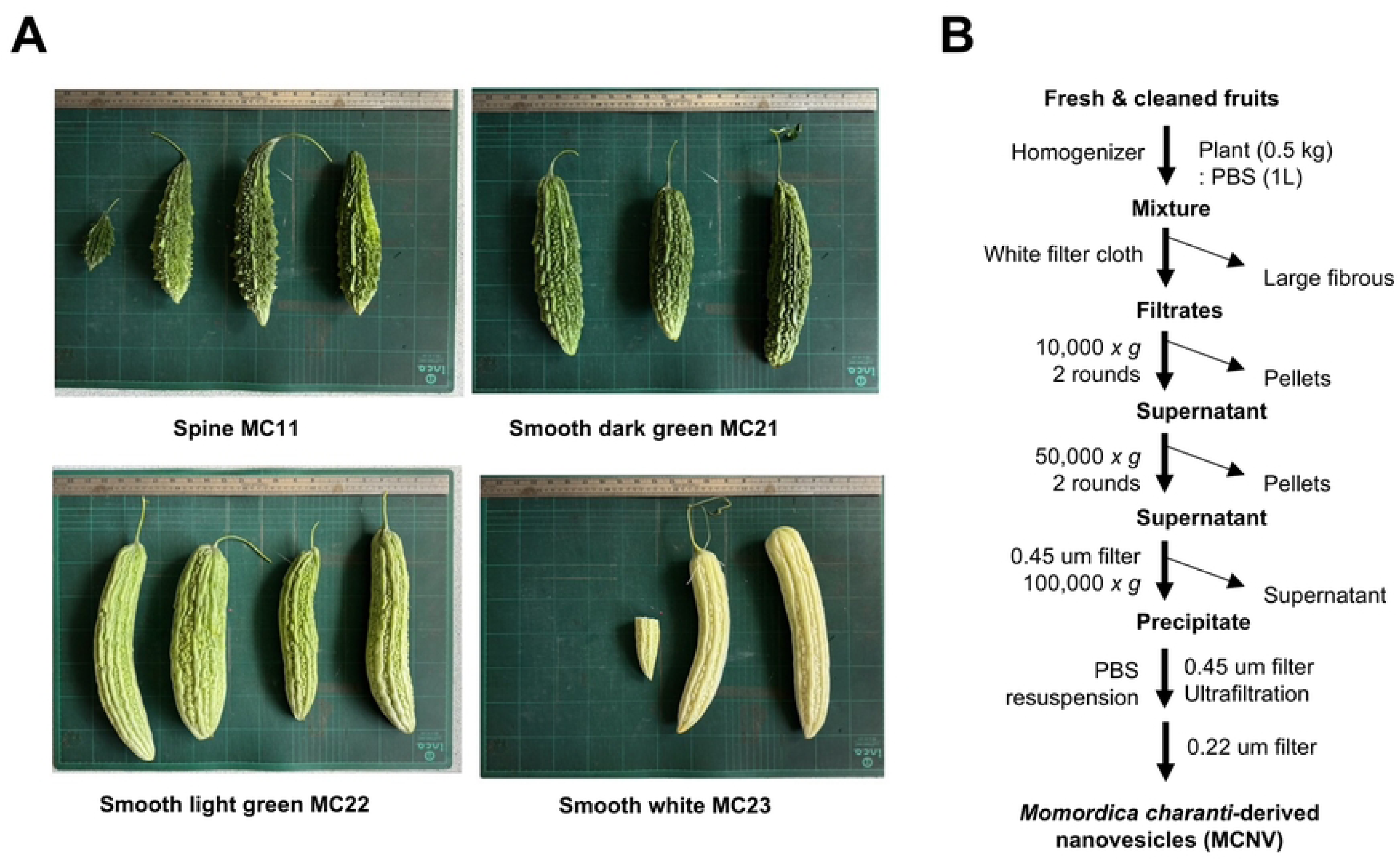
Morphological characteristics of *Momordica charantia* lines and isolation workflow of *M. charantia*-derived nanovesicles (MCNVs). **(A)** Representative photographs of four *M. charantia* lines: spine MC11, smooth dark green MC21, smooth light green MC22, and smooth white MC23. **(B)** Schematic representation of the MCNV isolation procedure.

### 2.2 Nanoparticle tracking analysis (NTA)

The particle size distribution and concentration of the isolated particles were analyzed using a NanoSight Pro instrument (Malvern Panalytical, UK). Samples were diluted in filtered PBS to achieve an appropriate particle concentration for analysis. A 200-µL aliquot of each diluted sample was loaded into the instrument using a sterile syringe. Five videos were captured for each sample, and all measurements were performed at room temperature (RT). The particle concentrations obtained from the measurements were corrected using the corresponding dilution factors and expressed as particles/mL.

### 2.3 Cryogenic electron microscopy (Cryo-EM)

The samples containing the nanovesicles were submitted to the Research Frontier Facility (FRF), Mahidol University, for structural analysis. An aliquot of each sample (3 μL) was applied to a plasma-cleaned copper grid (C-flat R 1.2/1.3, 300 mesh, Electron Microscopy Sciences) and prepared via an automated grid plunger (Vitrobot Mark IV, Thermo Fisher Scientific) with the environmental chamber set at 100% humidity and 4 °C. The grid was blotted for 4.5 s and vitrified in liquid ethane. The frozen hydrated MCNVs were imaged via a cryogenic electron microscope (Glacios, Thermo Fisher Scientific) equipped with a Falcon 3EC. Cryo-EM imaging was performed at 73,000x and 120,000x magnification at 200 kV.

### 2.4 Total phenolic content measurement

Total phenolic contents were measured according to Folin-Ciocalteu assay[31,32]. Gallic acid was used as the standard phenolic compound and prepared at concentrations ranging from 1.56 – 100.00 µg/mL. The nanovesicle samples were prepared with a 2-fold dilution from the highest concentration (100 μg/mL). 20 μL of standards or samples were mixed with 100 µL of Folin-Ciocalteu reagent, and 80 μL 7.5% sodium carbonate, and after incubation at RT for 30 min, absorbances were measured at 760 nm via a SpectraMax iD5e multi-mode microplate reader (Molecular Devices, USA). Standard curve was plotted using concentrations of gallic acid and absorbances, and the levels of phenolic compounds in MCNVs were reported as µg/mL gallic acid equivalent.

### 2.5 Total flavonoid content measurement

The aluminum chloride assay was used for the determination of total flavonoid contents[33]. Quercetin was used as the standard flavonoid. It was prepared at concentrations ranging between 1.56 – 100.00 μg/mL. In each well of a 96-well plate, 50 μL of standard or samples were mixed with 150 μL of 10% aluminum chloride. After incubation for 6 min at RT, the absorbances were measured at 430 nm. A standard curve was constructed by plotting the measured absorbance values against the corresponding quercetin concentrations. The contents of flavonoids in samples were reported as μg/mL quercetin equivalent.

### 2.6 DPPH (2,2-diphenyl-1-picrylhydrazyl) assay

The antioxidant activity was monitored by the reduction reaction of the DPPH free radical (2,2-diphenyl-1-picrylhydrazyl). The sample (100 μL) was mixed with 100 μL of DPPH solution (0.2 mM) freshly dissolved in methanol and incubated at RT in the dark for 30 min. Trolox (Sigma‒Aldrich, USA) was used as a standard antioxidant. The DPPH radical-scavenging activity was calculated using the formula described in our previous work [29,30].

### 2.7 Ferric Reducing Antioxidant Power (FRAP)

FRAP reagent was freshly prepared by mixing 100 mM acetate buffer pH 3.6, 10 mM 2,4,6-Tris(2-pyridyl)-striazine in 40 mM HCl, and 20 mM FeCl3 (10:1:1). The samples and standards were prepared in a similar way as in the DPPH assay. The reaction mixture composed of 20 μL of samples or standards and 180 μL of reaction mixture. The absorbance was measure at 595 nm.

### 2.8 Cell culture

The human neuroblastoma SH-SY5Y (iCell-h187) cell line was purchased from iCell Bioscience, China. The cells were maintained in Dulbecco’s modified Eagle’s medium (DMEM): nutrient mixture F-12 (F12) (Gibco, USA) supplemented with 10% (v/v) fetal bovine serum (FBS) (HyClone, USA) and 1% (v/v) antibiotic-antimycotic 100X (Gibco, USA). The cells were maintained in a humidified incubator at 37 °C with 5% CO_2_ and 95% air (v/v).

### 2.9 MTT assay

The SH-SY5Y cells were plated on a 96-well plate at a density of 10,000 cells/well. Then, the cells were exposed to different concentrations of the MCNV (μg/mL) for 24 h. A control group was included in which cells received the same final volume of PBS. At the end of the experiment, cell viability was determined via an MTT assay (M5655, Sigma‒Aldrich, USA). The MTT stock reagent (5 mg/mL) was directly added to the conditioning media to obtain a final concentration (0.5 mg/mL) of the MTT reagent. The plates were further cultured for an additional 2.5-3 h. The insoluble formazan was dissolved in DMSO. Colorimetric determination was performed at 570 nm via a SpectraMax iD5e multi-mode microplate reader. The data were normalized to the control data and are presented as the relative cell viability.

### 2.10 Crystal violet staining

Cells were seeded on a 96-well plate at a density of 10,000 cells/well and exposed to MCNVs (50 μg/mL) for 72 h. Following treatment, the conditioned media were removed, and the cell layer was fixed and stained with 0.5% crystal violet solution (APPC251762.1606, LaboChema, Latvia) for 10 min at RT. The stained cells were subsequently rinsed 4–5 times with distilled water (DW) until the background staining was completely removed. After air-drying, the retained crystal violet was solubilized using 1% SDS in water, and the absorbance was measured at 595 nm. Cell viability was expressed as a percentage relative to the untreated control based on the normalized absorbance values.

### 2.11 Immunocytochemistry

The PKH26 red fluorescent cell linker mini kit for general cell membrane labeling (MINI26, Sigma‒Aldrich, USA) was used to observe the cellular localization of the nanovesicles in human SH-SY5Y cells. The PKH26 red fluorescent cell linker mini kit for general cell membrane labeling (MINI26, Sigma‒Aldrich, USA) was used to observe the cellular localization of WGNV by neuronal cells. The mixture was combined with 200 μL of the nanovesicles, 3 μl of PKH26 dye, and 0.5 mL of Diluent C and incubated for 5 min at RT. The reaction was terminated by adding 5 mL of 1% BSA. The collection of labeled particles and removal of excess free dye were performed via Macrosep advance centrifugal devices as described previously. Then, the lipophilic dye-tagged particles were collected, resuspended in complete culture media, and incubated with the cells for 24 h. The cells were fixed with 4% paraformaldehyde for 20 min at RT and rinsed three times with 1x PBS. The cells were then permeabilized in 0.2% Triton X-100 for 20 min at RT. The plates were washed with PBS three times. Nonspecific binding was blocked with 1% BSA in PBS for 30 min at 37 °C. The cells were stained with anti-βIII-tubulin (T8578, Sigma‒Aldrich, USA) on parafilm for 30 min at 37 °C before being washed with PBS three times, each for more than 5 min. The cells were subsequently incubated with donkey anti-mouse IgG-FITC (sc-209, Santa Cruz Biotechnology, USA) for 30 min at 37 °C. The incubated cells were washed with PBS three times, washed with clean water, and mounted on slides using Fluoromount-G Mounting Medium with DAPI (00495952; Invitrogen, USA). Images were acquired via a Zeiss LSM 800 confocal laser scanning microscope.

### 2.12 In vitro acetylcholinesterase assay

Measurement of acetylcholinesterase (AChE) activity was performed as described in previous work[34,35]. Human SH-SY5Y cells were seeded in 60-mm culture dishes at a density of 3 × 10^5^ cells per dish and treated with MCNVs (50 μg/mL) for 24 h. Following treatment, the cells were harvested, and total cell lysates were homogenized in 1x PBS containing 1% Triton X-100. Protein concentrations were determined using a Pierce BCA protein assay kit (23225, Thermo Scientific, USA), and 20 μg of total protein per sample was used to measure AChE activity using the commercial kit (MAK119, Sigma-Aldrich, USA), according to the manufacturer’s protocol. Absorbance was measured at 412 nm using a SpectraMax iD5e multi-mode microplate reader. AChE activity was calculated relative to that of the untreated control.

### 2.13 LC–MS-based metabolite analysis

Metabolite profiling of lyophilized MCNV11 was performed using a liquid chromatography–quadrupole time-of-flight mass spectrometry (LC–QTOF–MS) platform, following a previously published protocol[36]. Briefly, samples were extracted with 100 µL of 70% methanol containing sulfadimethoxine (50 ng/mL) as an internal standard to enable subsequent signal normalization. The mixture was thoroughly vortexed and sonicated for 10 min. Following extraction, the samples were centrifuged at 14,000 rpm for 10 min, and the clarified supernatants were carefully transferred into liquid chromatography–mass spectrometry (LC–MS) vials for instrumental analysis.

Chromatographic separation was conducted on an Agilent LC system equipped with a Poroshell 120 EC-C18 column (2.1 × 100 mm, 2.7 µm particle size) maintained at 50°C. The injection volume was set to 10 µL, and the flow rate was maintained at 0.4 mL/min throughout the analysis. Mass spectrometric detection was performed via an Agilent LC-QTOF 6545XT operated in high-resolution acquisition mode under both positive and negative electrospray ionization (ESI) conditions (**S2 Fig**). The raw data were processed via MS-DIAL software version 5.3. Metabolite annotation considered M+H adducts in positive mode and M−H adducts in negative mode. Metabolite identification was carried out by matching accurate mass, retention time, and MS/MS fragmentation patterns against multiple spectral libraries, including the MS-DIAL ESI (+/−) MS/MS database from authentic standards [37], the Fiehn/Vaniya natural product library, and the BMDMS-NP database [38] The identification criteria included a retention time window of 0.2–18 min, a sample-to-blank ratio of at least 100, an identification score ≥ 0.7, and a mass error tolerance within ± 25 ppm. Using these stringent criteria, a total of 389 metabolic features were detected in positive ionization mode, and 140 features were detected in negative ionization mode. Detailed information on the annotated metabolites is provided in **S1 File**.

### 2.14 Pathway enrichment analysis

Metabolite enrichment analysis was performed using MetaboAnalyst version 6.0 (https://www.metaboanalyst.ca/MetaboAnalyst/home.xhtml)[39]. Metabolomic features obtained from positive and negative ionization modes were combined. Features with a total score below 1.00 were excluded, and the remaining features were converted to Human Metabolome Database (HMDB) (https://www.hmdb.ca/identifiers) for metabolite annotation[40–42]. Features that could not be assigned an HMDB identifier were removed. Of the 92 features submitted for database matching, 80 were successfully matched and retained for downstream enrichment analysis. Pathway-based enrichment analysis was conducted using the hypergeometric test, with pathway information obtained from RaMP-DB (https://rampdb.nih.gov/)[43], the Small Molecule Pathway Database (SMPDB)( https://smpdb.ca/) [44,45], and the Kyoto Encyclopedia of Genes and Genomes (KEGG) (https://www.genome.jp/kegg/) [46,47].

### 2.15 Statistical analysis

Statistical analyses were performed, and graphs were generated using GraphPad Prism version 8.0.1 (GraphPad Software). Differences among experimental groups were evaluated using one-way analysis of variance (ANOVA), followed by an appropriate multiple-comparison test. Statistical significance was set at p < 0.05.

## 3. Results

### 3.1 MCNVs exhibit nanoscale size distributions and characteristic double-membrane vesicular structures

MCNVs were isolated from four distinct *M. charantia* lines exhibiting different fruit morphologies and pericarp colors: spiny dark green (MC11), smooth dark green (MC21), smooth light green (MC22), and smooth white (MC23) (**Fig. 1A**). A combination of differential centrifugation and ultrafiltration was employed to isolate MCNVs (**Fig 1B**). The particle size distribution and concentration of the isolated MCNVs were subsequently determined using nanoparticle tracking analysis (NTA) (**Fig 2**). NTA revealed a unimodal particle size distribution, suggesting a relatively homogeneous particle population within each isolation. The modal particle sizes ranged from 82.5 to 117.5 nm, while the median particle sizes (D50) ranged from 95 to 121 nm. The D10 and D90 values ranged from 71 to 91 nm and 129 to 204 nm, respectively. Despite these numerical variations, all preparations exhibited particle size distributions within the nanoscale range, highlighting the consistent nanoscale characteristics of MCNVs. The isolation procedure yielded relatively high particle concentrations, reaching up to 10^11^ particles/mL across all MCNV samples (**Table 1**). These findings indicate that MCNVs derived from different *M. charantia* cultivates share similar nanoscale particle size characteristics.

**Figure 2.**
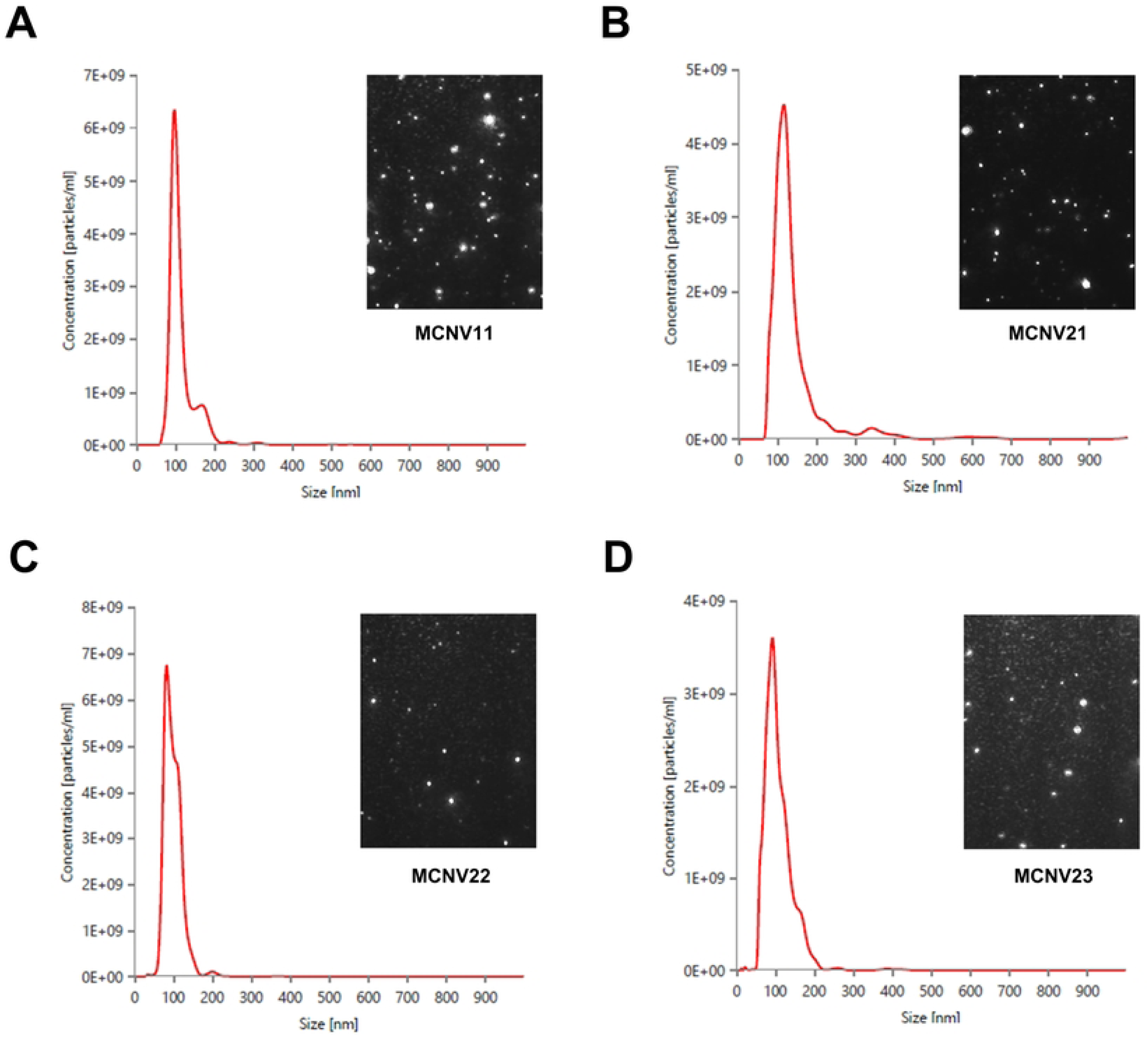
Nanoparticle tracking analysis (NTA) showing particle size distribution of MCNVs. NTA profiles illustrating the unimodal particle size distributions and representative particle scattering images of the isolated **(A)** MCNV11, **(B)** MCNV21, **(C)** MCNV22, and **(D)** MCNV23 preparations. Data were obtained from five independent measurements (n = 5).

**Table 1.** Summary of the particle size distribution and concentration of nanovesicles isolated from four different *Momordica charantia* (MCNV) lines.

| **Group** | **Mode (nm)** | **D10 (nm)** | **D50 (nm)** | **D90 (nm)** | **Concentration (particles/mL)** |
|---|---|---|---|---|---|
| MCNV11 | 97.5 ± 49 | 86 | 104 | 164 | 2.45 x 10<sup>11</sup> |
| MCNV21 | 117.5 ± 85 | 91 | 121 | 204 | 2.97 x 10<sup>11</sup> |
| MCNV22 | 82.5 ± 35 | 75 | 95 | 129 | 3.13 x 10<sup>11</sup> |
| MCNV23 | 92.5 ± 39 | 71 | 99 | 154 | 2.18 x 10<sup>11</sup> |

Furthermore, cryo-electron microscopy (Cryo-EM) was employed to examine the ultrastructural morphology of the isolated MCNVs and further confirm their vesicular characteristics. The analysis revealed nanoscale vesicular structures with characteristic double-membrane appearances across the MCNV preparations (**Fig 3**). These observations provide morphological evidence supporting the vesicular structure and exosome-like characteristics of the isolated particles. Collectively, the NTA and Cryo-EM findings demonstrate that the isolation procedure successfully recovered nanoscale particles exhibiting vesicle-like morphology from different *M. charantia* cultivates.

**Figure 3.**
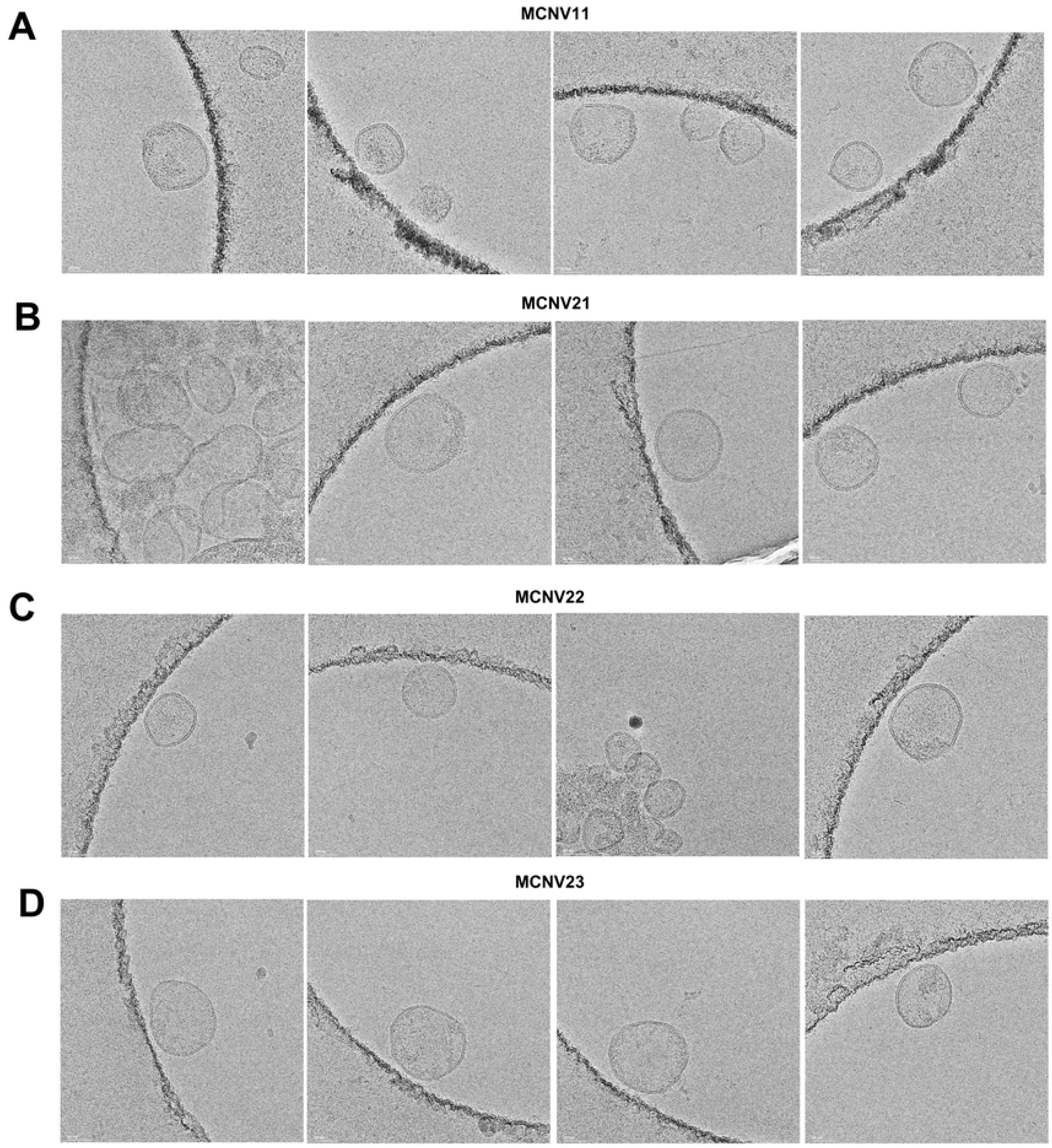
Representative Cryo-EM images showing the characteristic double-membrane structure of MCNVs. Scale bar is 50 nm.

### 3.2 MCNVs contain the phenolic and flavonoid contents but lack of intrinsic antioxidant properties

The phytochemical composition of the MCNV preparations was evaluated by determining their total phenolic content (TPC) and total flavonoid content (TFC). As presented in **Table 2**, the TPC values ranged from 41.644 to 68.178 µg/mL gallic acid equivalent, while the TFC values ranged from 0.60 to 3.60 µg/mL quercetin equivalent. MCNV21 exhibited the highest TPC (68.178 ± 0.009 µg/mL GAE) and TFC (3.60 ± 0.91 µg/mL QE). Nevertheless, all four preparations contained measurable amounts of phenolic and flavonoid compounds, suggesting that these phytochemical constituents were present across the different MCNVs.

**Table 2.** Phenolic and flavonoid contents and intrinsic free radical scavenging properties of MCNVs.

| **Group** | **Total phenolic content<br>(ug/mL Gallic acid equivalent)** | **Total flavonoid content<br>(ug/mL Quercetin equivalent)** | **DPPH** | **FRAP** |
|---|---|---|---|---|
| MCNV11 | 41.644 ± 0.006 | 1.36 ± 1.34 | > 100 μg/mL | > 100 μg/mL |
| MCNV21 | 68.178 ± 0.009 | 3.60 ± 0.91 | > 100 μg/mL | > 100 μg/mL |
| MCNV22 | 64.756 ± 0.008 | 1.49 ± 0.90 | > 100 μg/mL | > 100 μg/mL |
| MCNV23 | 47.644 ± 0.006 | 0.60 ± 0.44 | > 100 μg/mL | > 100 μg/mL |

Notably, despite the detectable phenolic and flavonoid contents, the MCNV preparations did not demonstrate substantial antioxidant activity in DPPH and FRAP assays. All four MCNV preparations exhibited DPPH and FRAP values exceeding 100 µg/mL. This observation suggests that the presence of phenolic and flavonoid compounds does not necessarily translate into strong antioxidant activity.

### 3.3 MCNV isolated from different lines shows different cytotoxicity profile in neuronal-like SH-SY5Y cells

To demonstrate inter-kingdom interaction, the MCNVs were primed with a lipophilic dye PKH26. The tagged nanovesicles were incubated with the cells. The immunocytochemistry revealed the presence of dot-like particles localized in the cells (**Fig 4A**). This data supports the fact that the isolated MCNVs were taken up by the mammalian receipting SH-SY5Ycells.

**Figure 4.**
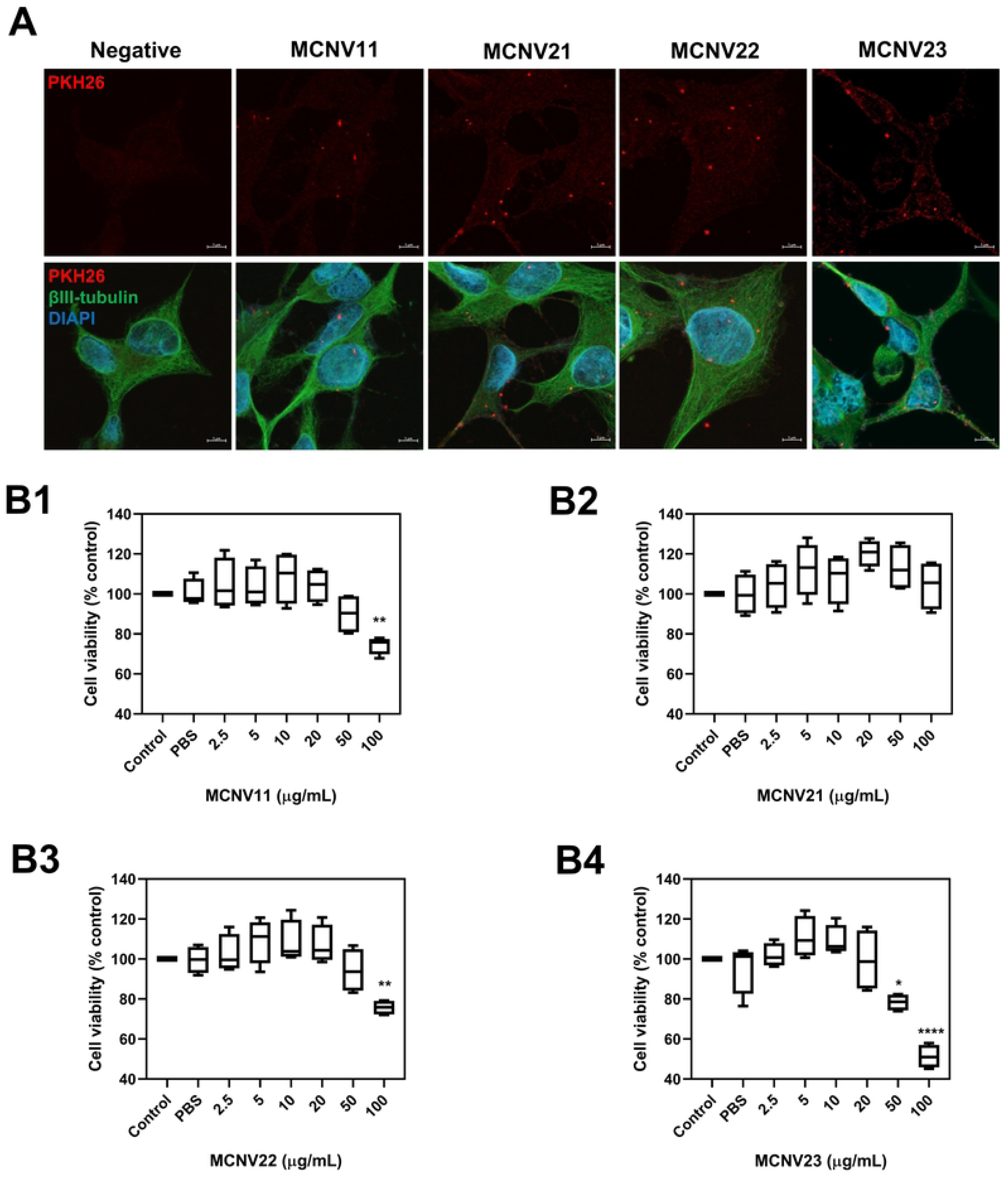
Effects of MCNVs on cellular uptake and viability in human SH-SY5Y cells. **(A)** Representative immunocytochemistry images showing punctate PKH26 fluorescence signals corresponding to PKH26-labeled MCNVs in SH-SY5Y cells. Quantitative analysis of cell viability in SH-SY5Y cells following treatment with different concentrations of **(B1)** MCNV11, **(B2)** MCNV21, **(B3)** MCNV22, and **(B4)** MCNV23, as determined by the MTT assay. Cell viability was expressed as a percentage relative to the untreated control. Data are presented as mean ± SD from four independent replicates (n = 4). Statistical significance: *p < 0.05, **p < 0.01, and ****p < 0.0001 compared with the untreated control.

Next to demonstrate the cellular toxicity of different MVNCs in SH-SY5Y cells, different concentrations (2.5-100 μg/mL) of the nanovesicles were applied to the cells for 24 h. The results demonstrated that the effects of MCNVs on SH-SY5Y cell viability varied (**Fig 4B**). MCNV11 and MCNV22 showed relatively comparable patterns (**Figs 4B1 and B3**). A reduction in cell viability was observed at higher concentrations (50 and 100 µg/mL). A statistically significant reduction was observed at 100 µg/mL for both preparations.

In contrast, MCNV21 showed no apparent reduction in cell viability across the tested concentration range (**Fig 4B2**). Meanwhile, MCNV23 exhibited a more pronounced concentration-dependent reduction in cell viability. Although cell viability was generally maintained at concentrations of 2.5–20 µg/mL, a significant reduction was observed at 50 µg/mL, with a further decrease to approximately 50% of the control at 100 µg/mL (**Fig 4B4**). These findings indicate that the cytotoxicity of MCNVs is line- and concentration-dependent.

The line-dependent cytotoxicity of MCNVs was further supported by the crystal violet staining assay. Following exposure to MCNVs (50 µg/mL) for 72 h, MCNV21 exhibited lower cytotoxicity, whereas the other *M. charantia*-derived nanovesicles caused significant toxicity in SH-SY5Y cells (**S1 Fig**). These findings further demonstrate the line-dependent differences in cytotoxicity profiles among the isolated MCNVs.

### 3.4 Cultivate-dependent effects of MCNVs on AChE activity in vitro

To investigate the in vitro effects of MCNVs on acetylcholinesterase (AChE) activity, SH-SY5Y cells were exposed to different MCNVs for 24 h. Following treatment, the cells were collected and lysed to obtain cellular extracts for AChE activity measurement. As shown in **Fig 5**, MCNV11 reduced AChE activity to approximately 70% relative to the untreated control (100%). MCNV21 also significantly reduced AChE activity, whereas MCNV22 and MCNV23 showed reductions that did not reach statistical significance. These findings suggest that MCNVs may modulate AChE activity in SH-SY5Y cells, although the magnitude of this effect varies among preparations isolated from different *M. charantia* strains.

**Figure 5.**
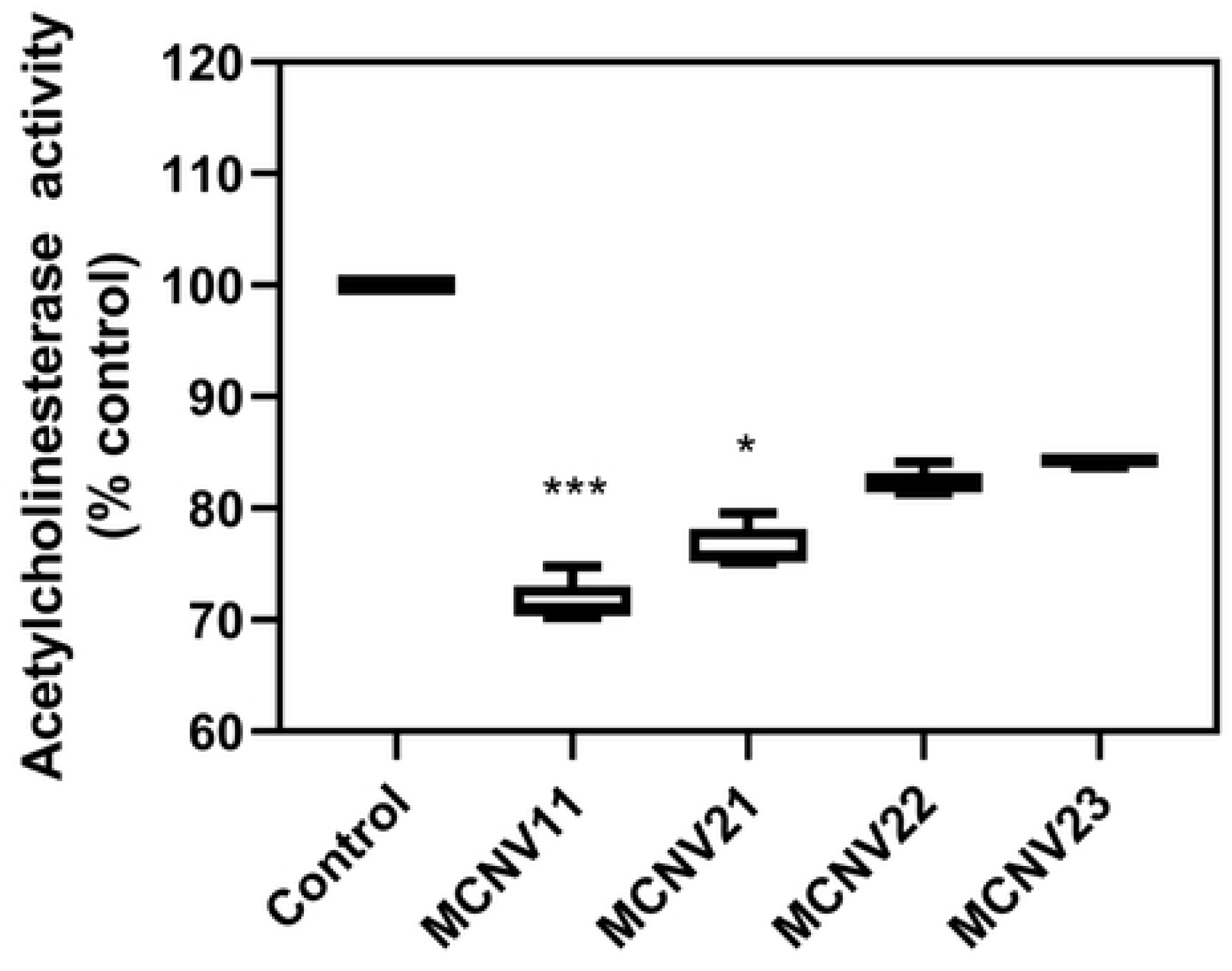
Effects of MCNVs on AChE activity in SH-SY5Y cells. The cells were treated with different MCNVs for 24 h, followed by cell collection and lysate preparation for AChE activity measurement. AChE activity was expressed as a percentage relative to the untreated control (100%). Data are presented as mean ± SD. Statistical analysis was performed using one-way ANOVA followed by a multiple-comparison test. Statistical significance: *p < 0.05 and **p < 0.01 compared with the untreated control.

### 3.5 A triterpenoid-rich, lipid-associated phytochemical composition of *M. charantia*-derived nanovesicles isolated from a spiny bitter gourd line

Notably, the MCNV11 bitter gourd line demonstrated pronounced AChE-reducing effects, suggesting that the phytochemical composition of this MCNVs may contribute to their biological activities. Therefore, further investigation is needed to identify the bioactive constituents potentially underlying the effects of MCNV11. LC–MS-based metabolomic profiling identified a total of 529 metabolites belonging to 192 ontology classes in MCNV11 (**S1 File**). The top 30 metabolite ontology classes are presented in **Figure 6**, ranked according to the number of identified metabolites in each class. Notably, triterpene saponins (63 metabolites) and triterpenoids (44 metabolites) were the two predominant classes, followed by terpene glycosides (14 metabolites), long-chain fatty acids (13 metabolites), linoleic acids and derivatives (12 metabolites), and purine nucleosides (12 metabolites). Other relatively abundant classes included cucurbitacins, medium-chain fatty acids, and dipeptides. These findings indicate that the nanovesicles contain a chemically diverse metabolite profile, with a particularly prominent representation of triterpenoid-related compounds, alongside lipid-related and other bioactive metabolite classes.

**Figure 6.**
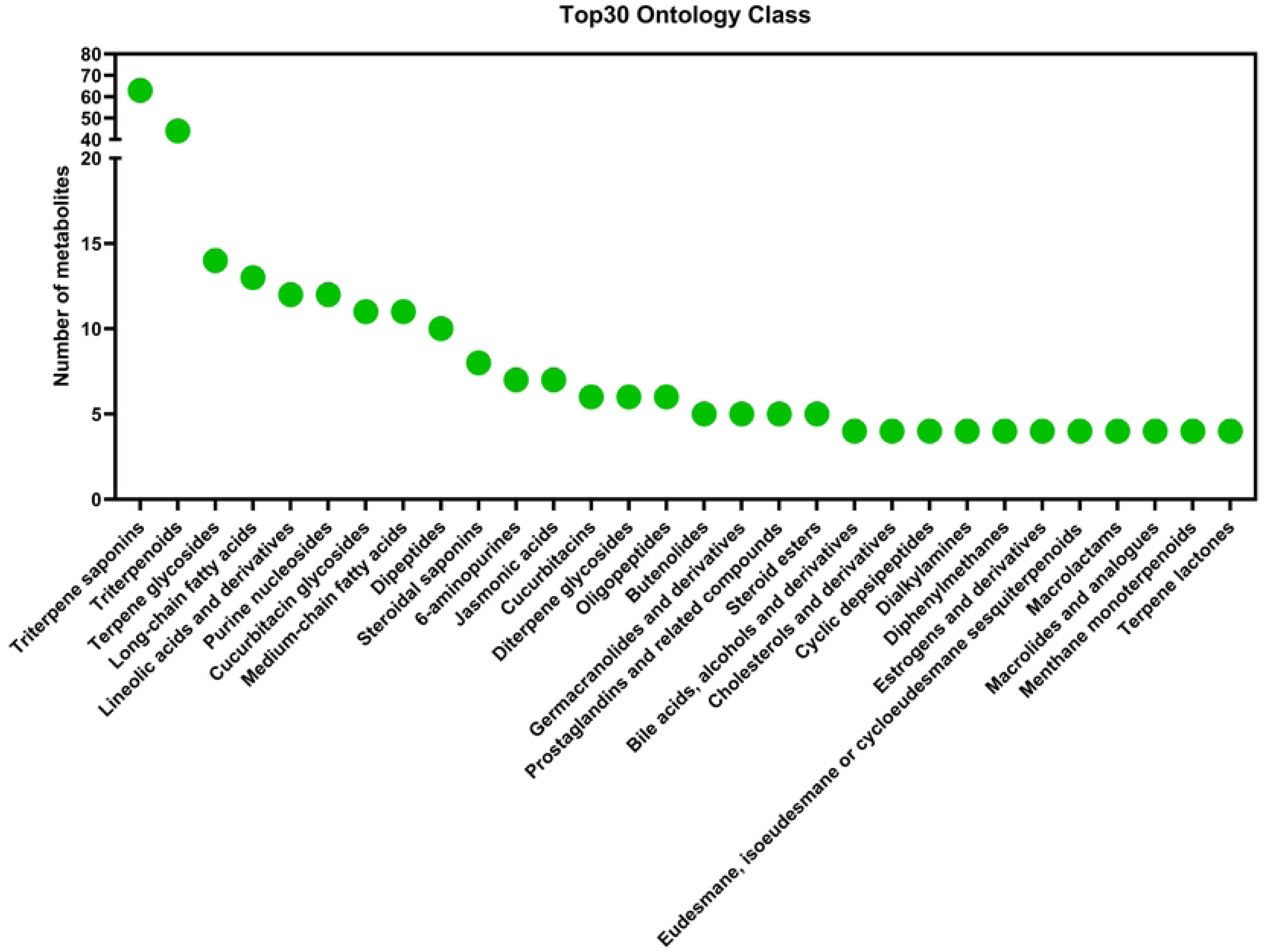
Putative metabolite ontology classification of MCNV11 based on untargeted LC–MS analysis. The scatter plot illustrates the top 30 ontology classes ranked by the number of annotated metabolites. A total of 529 putatively identified metabolites were classified into 192 ontology classes. A full list is provided in **S1 File**.

Metabolite enrichment analysis further revealed the biochemical diversity of MCNV11, highlighting several interconnected metabolic pathways associated with nucleotide metabolism, amino acid metabolism, redox regulation, and lipid biosynthesis. Among these, purine and pyrimidine metabolism, methionine metabolism, and spermidine and spermine biosynthesis represented notable enriched metabolic categories (**Fig 7**). Of particular interest, glutathione metabolism was identified across the enrichment analyses, suggesting the presence of metabolites associated with cellular redox-related biochemical processes. Furthermore, the enrichment of one-carbon metabolism, nicotinate and nicotinamide metabolism, and pantothenate and CoA biosynthesis highlighted additional metabolic signatures associated with cellular metabolic homeostasis. Notably, the enrichment of glycerophospholipid metabolism and unsaturated fatty acid biosynthesis highlighted the presence of lipid-associated metabolites, which are of particular interest when characterizing membrane-enclosed plant-derived nanoparticles. Collectively, these findings demonstrate the diverse metabolic composition of MCNV11 and provide a broader biochemical perspective on the potential biological relevance of *M. charantia*-derived nanovesicles.

**Figure 7.**
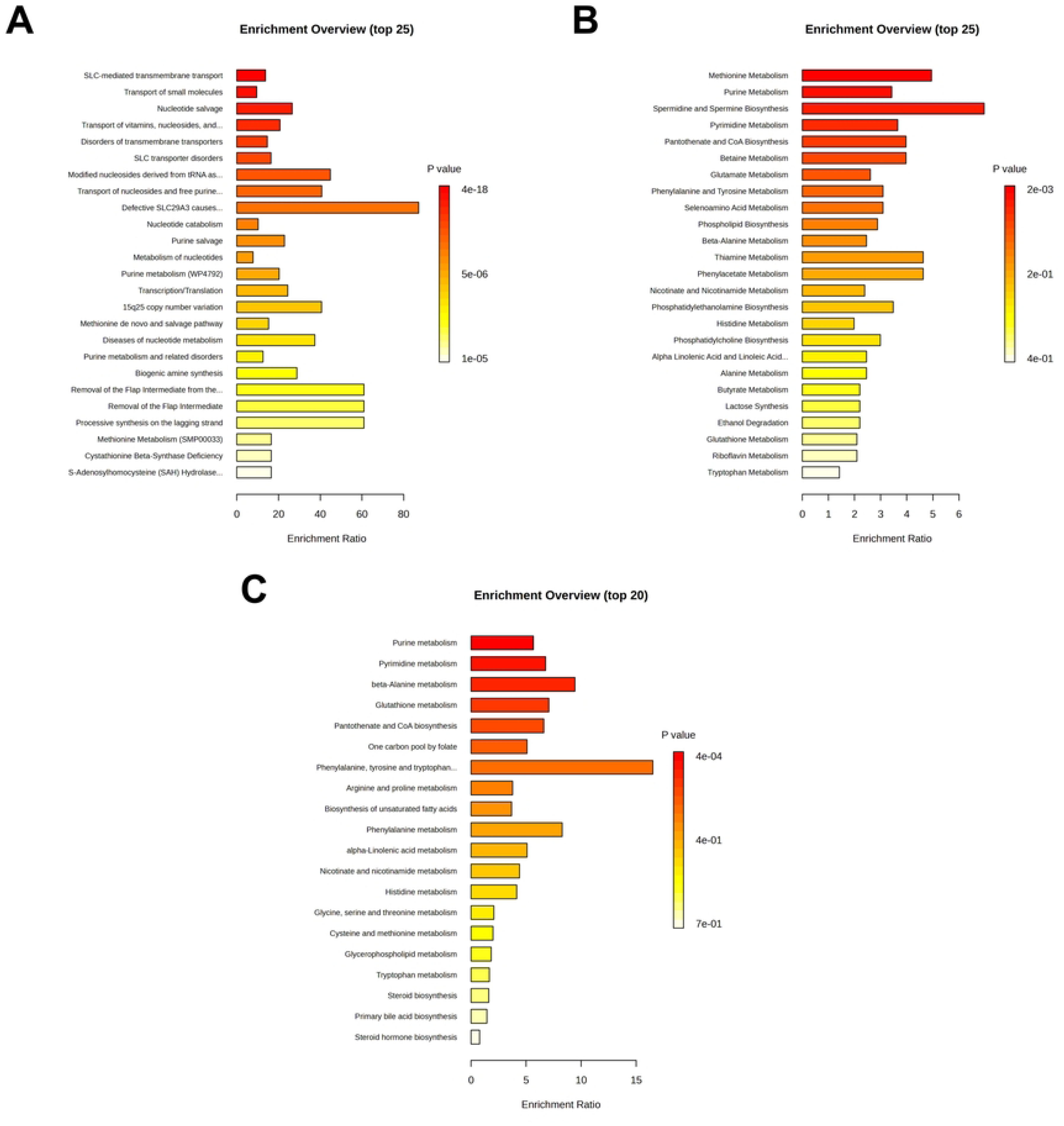
Pathway enrichment analysis of identified metabolites in MCNV11. Bar plots showing the top 25 enriched metabolite sets identified using three pathway databases: **(A)** RaMP-DB, **(B)** SMPDB, and **(C)** KEGG. Metabolite enrichment analysis was performed using the hypergeometric test in MetaboAnalyst version 6.0.

## 4. Discussion

The present study provides comparative evidence that PDNVs isolated from different lines of *Momordica charantia* exhibit distinct biological properties, despite originating from the same plant species. By investigating four phenotypically distinct lines, including spiny, smooth dark-green, smooth light-green, and smooth white varieties which cover the majority of commercially available segments, this study extends current understanding of PDNV heterogeneity beyond comparisons between different plant species. The findings demonstrate line/cultivar-dependent differences in cellular viability and AChE-related activity in human SH-SY5Y neuron-like cells, highlighting cultivar identity as an important consideration in the characterization and biomedical investigation of plant-derived nanovesicles.

The physicochemical characterization demonstrated that nanovesicles isolated from all four *M. charantia* lines exhibited nanoscale particle populations, with modal sizes ranging from 82.5 to 117.5 nm. Their characteristic vesicular morphology was further supported by cryogenic electron microscopy, which revealed structures with double-membrane appearances. These observations are consistent with previous studies demonstrating that edible plants are sources of naturally occurring nanoscale vesicles with lipid-associated structures and diverse biological activities [22–26,28]. Nevertheless, the present findings extend this concept by demonstrating that distinct phenotypic lines/cultivars within the same plant species can serve as sources of nanovesicle preparations with different biological profiles.

Previous metabolomic investigations have demonstrated that bitter melon cultivars with different fruit colors exhibit distinct phytochemical compositions. For example, comparative profiling of dark-green, pale-green, and white bitter melon pericarps revealed differences in flavonoid composition, suggesting that fruit phenotype is associated with variation in secondary metabolite profiles[20]. Similarly, comparative metabolite profiling of Indian Green and Chinese bitter melon cultivars identified diverse phenolic and triterpenoid constituents, with their distribution varying according to cultivar and fruit tissue[48]. These observations provide a plausible biological basis for the line/cultivar-dependent differences observed in the present study.

The cellular uptake experiment revealed punctate PKH26 fluorescence signals within SH-SY5Y cells following incubation with labeled MCNV preparations. This observation provides preliminary evidence that lipid-associated components of the isolated MCNVs can interact with neuronal cells and supports the possibility of inter-kingdom communication between plant-derived nanovesicles and mammalian cells. Such interactions are of particular interest because PDNVs have been investigated as naturally derived carriers of bioactive molecules with potential applications in cellular delivery and biomedical research. Previous studies have reported the internalization of plant-derived nanovesicles by mammalian cells, suggesting that their biological effects may involve the transfer or interaction of vesicle-associated molecular constituents with recipient cells[23,24,29].

An important finding of this study was the distinct cytotoxicity profiles exhibited by MCNVs derived from different *M. charantia* lines. Although all four preparations originated from the same plant species, their effects on SH-SY5Y cell viability differed substantially. MCNV11 and MCNV22 produced reductions in cell viability primarily at higher concentrations, whereas MCNV21 showed no apparent reduction across the tested concentration range. In contrast, MCNV23 exhibited a more pronounced concentration-dependent reduction. These differences were further supported by the crystal violet assay, in which MCNV21 exhibited lower cytotoxicity than the other preparations following prolonged exposure. These findings indicate that the biological compatibility of PDNV cannot necessarily be generalized at the species level. Instead, line/cultivar-specific characteristics may influence their interactions with recipient cells. One possible explanation is that differences in phytochemical composition contribute to the distinct cellular responses. *M. charantia* contains a broad range of secondary metabolites, including triterpenoids, saponins, phenolic compounds, and other lipid-associated constituents[20,21]. Variations in the composition or relative distribution of these compounds among line/cultivars may influence cellular responses following exposure to their respective nanovesicle preparations.

In PDNV screening studies, antioxidant activity is often evaluated alongside total phenolic and flavonoid contents, as these phytochemical groups may contribute to free-radical-scavenging properties. In the present study, all four MCNVs contained measurable amounts of phenolic and flavonoid compounds. However, they did not exhibit substantial antioxidant activity in the DPPH and FRAP assays. This finding suggests that the presence of detectable phenolic and flavonoid compounds does not necessarily translate into measurable antioxidant activity in isolated PDNV preparations. It also highlights the limitations of using total phenolic and flavonoid contents alone as indicators of antioxidant capacity. In contrast, Feng et al. (2023) reported that MCNVs exhibited DPPH and hydroxyl radical-scavenging activities at relatively high concentrations (100–900 μg/mL)[28]. Overall, the findings indicate that the isolated MCNV preparations exhibited relatively limited free-radical-scavenging activity despite containing measurable phenolic and flavonoid compounds.

One of the most notable findings of this study was the ability of selected MCNV preparations to reduce cellular AChE activity in SH-SY5Y cells. AChE catalyzes the hydrolysis of acetylcholine and plays an essential role in regulating cholinergic neurotransmission. Impaired cholinergic signaling is associated with cognitive symptoms in AD, and AChE inhibitors, including donepezil, rivastigmine, and galantamine, are established pharmacological agents for the symptomatic management of the disease[4,6,7]. However, their clinical benefits are primarily symptomatic, and their use may be accompanied by adverse effects. Therefore, identifying naturally derived compounds or delivery platforms capable of modulating cholinergic-related pathways remains an area of interest in AD research. Previous studies have reported cholinesterase-related activities among phytochemical constituents of *M. charantia*[17–19]. However, to our knowledge, the potential of PDNVs to modulate AChE activity has not been specifically investigated. The present findings provide initial evidence that *M. charantia*-derived nanovesicles can influence cellular AChE activity, with the observed effects varying among different lines. These findings raise the possibility that MCNVs may serve as naturally derived platforms for presenting or delivering phytochemical constituents that influence cholinergic-related cellular responses. Further studies, including investigations of the underlying mechanisms and in vivo validation, are required to clarify their potential biological relevance.

To explore the potential chemical basis underlying the biological activity of MCNV11, LC–MS-based metabolomic profiling was performed on this preparation. The predominance of triterpenoid-related compounds is particularly noteworthy. Bitter melon is recognized as a rich source of cucurbitane-type triterpenoids and triterpenoid saponins, which contribute to its diverse pharmacological properties. Previous metabolomic studies have identified numerous cucurbitane-type triterpenoids in *M. charantia* fruits, including several structurally characterized saponins [25,49,50]. Similarly, comparative metabolomic analyses of different bitter melon cultivars have demonstrated substantial variation in triterpenoid, phenolic, and saponin profiles according to cultivar and tissue source. These previous observations are consistent with the diverse triterpenoid-related profile identified in MCNV11. Additionally, the identification of long-chain fatty acids, linoleic acid derivatives, and medium-chain fatty acids provides further insight into the lipid-associated chemical composition of the lipid nanovesicle preparation. These compounds may be associated with the lipid-rich nature of plant-derived vesicular preparations and could potentially influence membrane organization and physicochemical properties[25]. Triterpene saponins are particularly interesting in this context because their amphiphilic structures contain hydrophilic sugar groups and hydrophobic aglycones, allowing potential interactions with lipid bilayers. In contrast, relatively hydrophobic triterpenoids may associate with lipid-rich structures of the preparation. Together, these findings suggest that MCNV11 contains a complex combination of lipid-associated and phytochemical constituents that may contribute to its physicochemical and biological properties.

An interesting question is whether the triterpenoid-related constituents identified in MCNV11 contribute to its effects on cellular AChE activity. Previous investigations of *M. charantia* have demonstrated cholinesterase-related activity among certain isolated constituents[17–19]. This provides a rationale for further investigation to include targeted metabolomic validation using authentic reference standards, quantitative determination of candidate compounds, and comparative profiling of all four MCNV preparations. An additional promising direction would be to investigate whether MCNVs can serve as natural nanocarriers for delivering established AChE inhibitors or other neuroactive compounds. Such an approach would require direct evidence of cargo loading, encapsulation efficiency, release characteristics, and retained biological activity before any delivery-related claims could be made.

Several limitations should be considered when interpreting the findings of this study. First, although four phenotypically distinct *M. charantia* lines were compared, comprehensive metabolomic profiling was performed only on MCNV11. Consequently, the chemical differences underlying the different line/cultivar-dependent biological effects remain unclear. Comparative molecular profiling of all four preparations would provide valuable information regarding the relationship between cultivar-specific composition and biological activity. Second, the cellular uptake experiment relied on PKH26 fluorescence imaging. Although the observed intracellular fluorescence suggests interactions between MCNVs and SH-SY5Y cells, it does not definitively establish the internalization of intact nanovesicles. Further validation using high-resolution transmission electron microscopy (TEM) would help clarify their intracellular localization and provide additional ultrastructural evidence of nanovesicle uptake. Third, the biological investigations were conducted using SH-SY5Y neuroblastoma cells, which provide a useful in vitro model but do not fully represent mature neurons or the pathological environment of AD. Moreover, the AChE assay measured cellular enzyme activity following treatment and did not establish direct inhibition of purified AChE. Additional experiments should therefore investigate the underlying molecular mechanisms and determine whether the observed changes involve direct enzyme inhibition or alterations in AChE expression and cellular regulation. Finally, the metabolomic findings were based on putative LC–MS annotations. The identities and concentrations of candidate metabolites require further confirmation using targeted analytical methods and authentic standards. Future investigations should prioritize the identification and validation of bioactive constituents associated with MCNV11, followed by functional evaluation in more disease-relevant animal models of AD such as a 3xTg-AD mouse model. These studies should evaluate pharmacokinetics, brain distribution, safety, and effects on cholinergic-related molecular pathways. Importantly, behavioral assessments of learning and memory will be necessary to determine whether the observed cellular effects translate into measurable functional benefits.

## 5. Conclusion

The present study demonstrates that nanovesicles isolated from four phenotypically distinct *M. charantia* lines exhibit different biological properties in human SH-SY5Y neuron-like cells. Despite their shared botanical origin and broadly comparable nanoscale particle characteristics, the preparations displayed cultivar-dependent effects on cellular viability and AChE activity. These findings provide preliminary evidence that *M. charantia*-derived nanovesicles may influence cholinergic-related cellular activity and highlight their potential as candidates for further neuropharmacological investigation. More importantly, this study emphasizes the importance of accurate botanical identification, line/cultivar classification, and morphological documentation in PDNV research. Such characterization is essential for understanding biological heterogeneity, facilitating meaningful comparisons across studies, and improving the reproducibility of plant-derived nanovesicle-based biomedical investigations.

## Acknowledgments

The authors sincerely thank the Frontier Research Facility (FRF), Mahidol University, for providing cryo-EM instrument. The authors also acknowledge Institute of Molecular Biosciences, Mahidol University, for providing confocal microscopy and NTA services. Special thanks are extended to Baiya Phytopharm Co., Ltd., Bangkok, Thailand (https://baiyaphytopharm.com) for providing metabolomic analysis.

## Data availability

All data supporting the findings of this study are available from the corresponding author.

## Contribution (CRediT)

**Ekkaphot Khongkla:** Conceptualization, Data curation, Formal analysis, Funding acquisition, Investigation, Methodology, Project administration, Validation, Visualization, Writing-original draft preparation.

**Panitch Boonsnongcheep:** Formal analysis, Investigation, Validation, Resources, Writing-review & editing.

**Pipob Suwanchaikasem:** Data curation, Formal analysis, Visualization.

**Anthimos Makis Kampouridis:** Resources, Writing-review & editing.

